# Neuronal Toll-Like Receptor 4 Signaling Contributes to Cognitive Dysfunction in Chronic Kidney Disease

**DOI:** 10.64898/2026.12.28.777137

**Authors:** Dev Kumar, Jian Xie, Chou-Long Huang

## Abstract

**Background:** Cognitive impairment is a common comorbidity of chronic kidney disease (CKD). Toll-like receptor 4 (TLR4) is a key mediator of innate immune responses. Excessive activation of microglial TLR4 contributes to central nervous system (CNS) inflammation. However, the specific role of neuronal TLR4 in CKD-associated cognitive impairment remains unknown.

**Methods:** We employed 2 experimental mouse models of CKD: adenine diet-induced CKD and 5/6 nephrectomy. Hippocampus-dependent spatial learning and memory were assessed using the Barnes maze. Renal and hippocampal inflammatory responses, as well as hippocampal glial reactivity, were evaluated in CKD mice. To determine the contribution of TLR4, both global *Tlr4* knockout mice and neuron-specific *Tlr4* conditional knockout mice were examined.

**Results:** CKD mice exhibited impaired hippocampus-dependent spatial memory, demonstrated by increased distance traveled and longer latency to locate the target during the Barnes maze probe trial, together with a shift toward less efficient and more random search strategies. CKD was associated with increased expression of inflammatory cytokines in both the kidney and hippocampus, along with enhanced CNS glial reactivity, as evidenced by increased glial fibrillary acidic protein (GFAP) immunoreactivity and activated microglial morphology. Global deletion of *Tlr4* attenuated CKD-associated spatial memory impairment. Similarly, neuron-specific deletion of *Tlr4* ameliorated CKD-associated cognitive deficits without affecting the severity of renal dysfunction.

**Conclusions:** CKD induces inflammatory responses in both the kidney and hippocampus. Neuronal TLR4 mediates CKD-associated spatial memory impairment, potentially linking inflammatory signaling to cognitive dysfunction. These findings identify neuronal TLR4 as a critical mediator of CKD-associated cognitive dysfunction and a potential therapeutic target.

## Introduction

Chronic kidney disease (CKD) is a systemic disease affecting many extra-renal organ systems. Neurological consequences, including cognitive dysfunction, are common and may occur before the development of end-stage kidney disease and worsen with progressively deteriorating renal function^1–3^. CKD-associated cognitive impairment affects several cognitive domains, notably attention, executive function, processing speed, memory and others^4–6^. Clinically, these cognitive deficits are relevant as they are related to worse self-management and treatment adherence, lower quality of life, and greater rates of mortality and hospitalization^5,7^. The causes of CKD in humans are heterogeneous; pathogenesis of CKD-associated cognitive dysfunction is therefore multifactorial, at least partly connected to the underlying cause of CKD^6^. For example, diabetes mellitus and hypertension, the top two causes of CKD, may cause cerebrovascular injuries contributing to cognitive impairment. Accumulation of uremic toxins, anemia, tissue hypoxia, oxidative stress, endothelial dysfunction, blood–brain barrier disruption, etc., have also been implicated in neurological alterations in CKD^8,9^. These mechanisms, however, may not fully account for the CKD-associated neurological phenotype^10,11^. Growing evidence suggests that CKD induces chronic systemic inflammation, which may lead to neuroinflammation^12^. Neuroinflammation is a leading cause of neuronal dysfunction and cognitive decline in many neurological diseases^13,14^. Thus, systemic-to-central inflammatory signaling may be an important component of pathological kidney–brain communication underlying cognitive impairment in CKD^15,16^.

Inflammatory mediators disrupt neuronal circuits for learning and memory by affecting neuronal signaling, synaptic plasticity, and activating astrocytes and microglia that regulate neuronal functions^17,18^. TLR4 is a pattern-recognition receptor that recognizes pathogen- and damage-associated molecular patterns and is an important regulator of innate inflammatory signaling^19,20^. Abundant studies have focused on TLR4 signaling in microglia and other glial populations because of their immunological functions^21–24^. Neurons also express TLR4, and its activation affects neuronal excitability as well as responses to inflammatory stress^19,25^. Thus, neurons are not only simply downstream targets of TLR4-mediated cytokines released from microglia but may also directly sense and translate inflammatory stress into altered neural function.

The presence of neuroinflammation in CKD is established, but the direct contribution of neuronal TLR4 to the neurological consequences of CKD remains largely unexplored^26,27^. In rodent and human CKD, circulating levels of inflammatory mediators are increased. In rodents, these are associated with activation of astrocytes and microglia, altered hippocampal inflammatory signaling, and abnormalities in learning and memory^28^. Global genetic deletion of TLR4 improves neuroinflammation^12,29–31^. Whether these are due to amelioration of renal, systemic, and/or glial inflammation is unknown. In the present study, we investigated the role of brain TLR4, with particular emphasis on neuronal TLR4 signaling, in CKD-associated neuroinflammation and cognitive dysfunction.

## Materials and Methods

### Animals and CKD Models

Male C57BL/6J and 129/Sv-background mice at ∼8 weeks of age were employed. Mice were housed in a controlled setting with a 12 h light/dark cycle with *ad libitum* access to food and water. All the procedures were authorized by the University of Iowa IACUC (protocol 6031990). For adenine-induced CKD, C57BL/6J and 129/Sv-background mice were fed 0.2% adenine chow (Teklad Custom Research Diets, Inotiv; TD.240070). After ∼ 4 weeks adenine chow, diets were switched to the normal chow for 1–2 weeks to avoid excessive body-weight loss. For 5/6 nephrectomy, 129/Sv-background mice were anesthetized with 2.5% isoflurane for induction and maintained during 5/6 nephrectomy. The right kidney was removed after ligation of its arteries and ureter, and the left renal poles were cauterized, leaving around one-third of the kidney. Postoperative analgesia was provided by carprofen (5 mg/kg). Sham controls underwent kidney exposure without ablation.

### *Tlr4*-Deficient Mice

Global *Tlr4*-knockout mice and wild-type (WT) littermate controls were on a C57BL/6 genetic background. Neuronal conditional-knockout animals were generated by crossing *Tlr4^f/f^* mice with neuronal-specific Syn1(synapsin-1)-Cre mice, while Cre-negative *Tlr4^f/f^* mice served as controls. Each experiment included control and adenine-treated groups of each genotype.

### Renal Function Assessment and Inclusion Criteria

BUN, hematocrit, and 24-hour urine output were determined after behavioral testing. Blood was collected from the retro-orbital plexus in heparinized capillaries for measurement of hematocrit using a HemataStat II analyzer. Serum BUN was measured with a Pointe Scientific reagent set (B7552-150). BUN >50 mg/dL, hematocrit <30% indicated severe CKD. CKD eligibility was assessed independent of behavioral outcomes.

### Behavioral Testing

The Barnes maze contained 20 peripheral holes, a fixed escape hole, and stable distal cues on 4 walls. Acquisition (training) was composed of four trials per day for four days (each ≤3 minutes), and daily measurements were averaged within animals. On the 5th day, probe trials were carried out for 90 s without the escape hole. Distance to the target was measured as the primary outcome of the probe test, and the primary latency was measured as a secondary outcome. Based on the predefined criteria, the search strategy was classified as direct, serial, or random trajectory. During acquisition, median absolute deviation (MAD) was used, and robust regression and outlier removal (ROUT, Q=1%) during probe testing flagged observations for technical evaluation but did not automatically exclude them.

### Cytokine Gene Expression by rRT-qPCR, Immunological and Histological Analyses

After behavioral and renal examinations, tissues were collected using approved protocols. RNA was extracted with TRIzol, processed with DNase, and reverse transcribed using iScript. Cytokine expression was assessed by SYBR Green RT-qPCR. Renal and hippocampal transcripts were normalized to 18S and HPRT, respectively, using 2–ΔΔCt. Primer sequences used for RT-qPCR are provided in Supplementary Table S1. Astrocytic reactivity and microglial morphology were assessed by GFAP immunofluorescence and CX3CR1-GFP fluorescence, respectively. Three matched 30-µm dorsal hippocampal slices per animal, from ∼–1.7 to –2.2 mm from Bregma, were imaged under the same conditions. Measurements were averaged within each animal, with individual animals serving as biological replicates.

### Statistical Analysis

Analyses were performed using GraphPad Prism 11. Animals were biological replicates, and values are expressed as mean ± SEM. Unpaired two-tailed *t*-tests were performed; Welch’s correction was applied when equal variances could not be assumed. Two-way ANOVA with Šídák corrections was employed for genotype-by-CKD tests unless otherwise stated. Acquisition: repeated measures ANOVA with Geisser–Greenhouse correction. Search strategies used Fisher–Freeman–Halton exact tests, followed by prespecified pairwise comparisons for four-group studies.

## Results

### Adenine-Induced CKD Impairs Hippocampus-Dependent Spatial Memory

We first used adenine-diet feeding to induce CKD in mice. The advantage of the model is the consistency and the universality across different mouse strains and genetic background^32^. Mice were fed adenine or control diets for 12 weeks; Barnes maze was performed during the last 2 weeks (Figure 1A). Thereafter, mice were placed in metabolic cages for 24-hour urine collection followed by euthanasia, blood urea nitrogen (BUN) and hematocrit analysis. As shown, mice fed adenine-diet developed CKD demonstrated by relative polyuria, drop in hematocrit, and rise in BUN levels compared to control mice (Figure 1B-D). We used Barnes maze behavioral testing to examine cognitive function in mice (Supplementary Figure S1). During Barnes maze acquisition phase, distance traveled and latency to the target progressively decreased across the period reflecting spatial learning of the task (Figure 1E,F). These analyses overall revealed no significant differences between CKD and control mice, indicating that CKD mice induced by adenine diet feeding did not affect learning. Following the four-day acquisition phase, mice were subjected to probe trial for analysis of spatial memory retention. In the probe trial, we also analyzed the distribution of search strategies besides the distance travelled and the latency (Supplementary Figure S1). In these trials, CKD mice exhibited less preference for the target hole and traveled a significantly greater distance to the target location than control mice (Figure 1G). Probe latency was also significantly increased in CKD mice (Figure 1H). Consistent with reduced spatial memory, CKD mice used fewer direct searches and more serial and random search strategies than controls, resulting in a significant shift in search-strategy distribution (Figure 1I; Supplementary Figure S2). Together, these results suggest impaired spatial memory retention in adenine-induced CKD.

**Figure 1.**
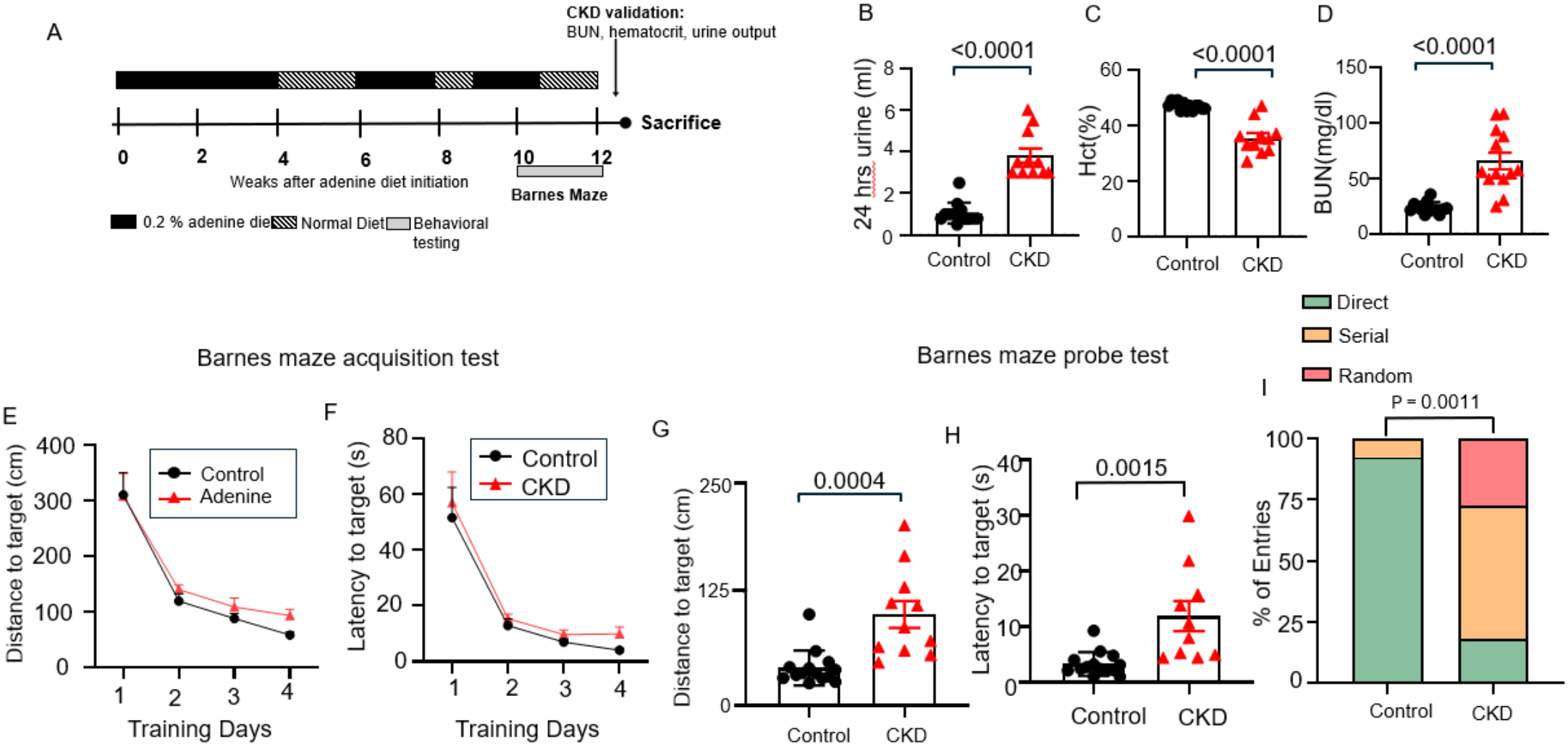
Adenine-induced CKD impairs hippocampus-dependent spatial memory. (A) Experimental timeline for induction of CKD with a 0.2% adenine diet and subsequent behavioral and physiological assessments. Mice were intermittently returned to a normal diet when body-weight loss exceeded the predefined threshold. (B–D) CKD characterization by 24-h urine output, hematocrit (Hct), and blood urea nitrogen (BUN), respectively. (E, F) Distance traveled to the target and latency to reach the target during Barnes maze acquisition, respectively. Two-way repeated-measures ANOVA with Geisser–Greenhouse correction revealed a significant effect of training day (E, P < 0.0001; F, P < 0.0001), but no significant group effect (E, P = 0.3051; F, P = 0.3822) or group × training-day interaction (E, P = 0.6758; F, P = 0.8415). (G) Distance traveled to the target during the probe trial was significantly greater in CKD mice than in controls (P = 0.0004). (H) Latency to reach the target during the probe trial was significantly longer in CKD mice than in controls (P = 0.0015). (I) Distribution of direct, serial, and random search strategies during the probe trial differed significantly between control and CKD mice (P = 0.0011). Sample sizes (control/CKD): n = 13/11 (B–D), 14/11 (E–I) mice. Data are presented as mean ± SEM where applicable. Statistical comparisons in B–D and G–H were performed using unpaired two-tailed t-tests. Search-strategy distributions were analyzed using Fisher–Freeman–Halton exact tests.

### 5/6 Nephrectomy Reproduces CKD-Associated Spatial Memory Impairment

We further evaluated the effect of CKD on cognitive function using an independent model. Mice were rendered CKD by undergoing 5/6 nephrectomy (5/6 Nx) (Figure 2A). Control mice received sham surgery. As previously reported by us, 10-12 weeks after 5/6 Nx mice developed CKD demonstrated by increased urine output, decreased hematocrit, and increased BUN levels relative to control (Figure 2B-D). As in adenine-fed CKD mice, distance traveled to the target during the acquisition phase progressively decreased in 5/6 Nx-CKD as well as control mice. The overall effect of 5/6 Nx-CKD did not reach statistically significant difference compared with control (Figure 2E). Unlike in adenine-fed CKD mice, the primary latency was significantly greater in 5/6 Nx-CKD versus control mice (Figure 2F). In the probe trial, CKD mice traveled significantly farther than control mice before reaching the target location, indicating reduced spatial memory retention (Figure 2G). A similar pattern was also observed in the primary latency (Figure 2H). CKD mice showed fewer direct searches and more serial and random strategies, with a significant difference in search-strategy distribution between Control and CKD mice (Figure 2I). Therefore, 5/6 nephrectomy replicated the spatial memory defect observed in adenine-induced CKD, establishing cognitive dysfunction as a reproducible outcome of experimental CKD rather than a model-specific effect.

**Figure 2.**
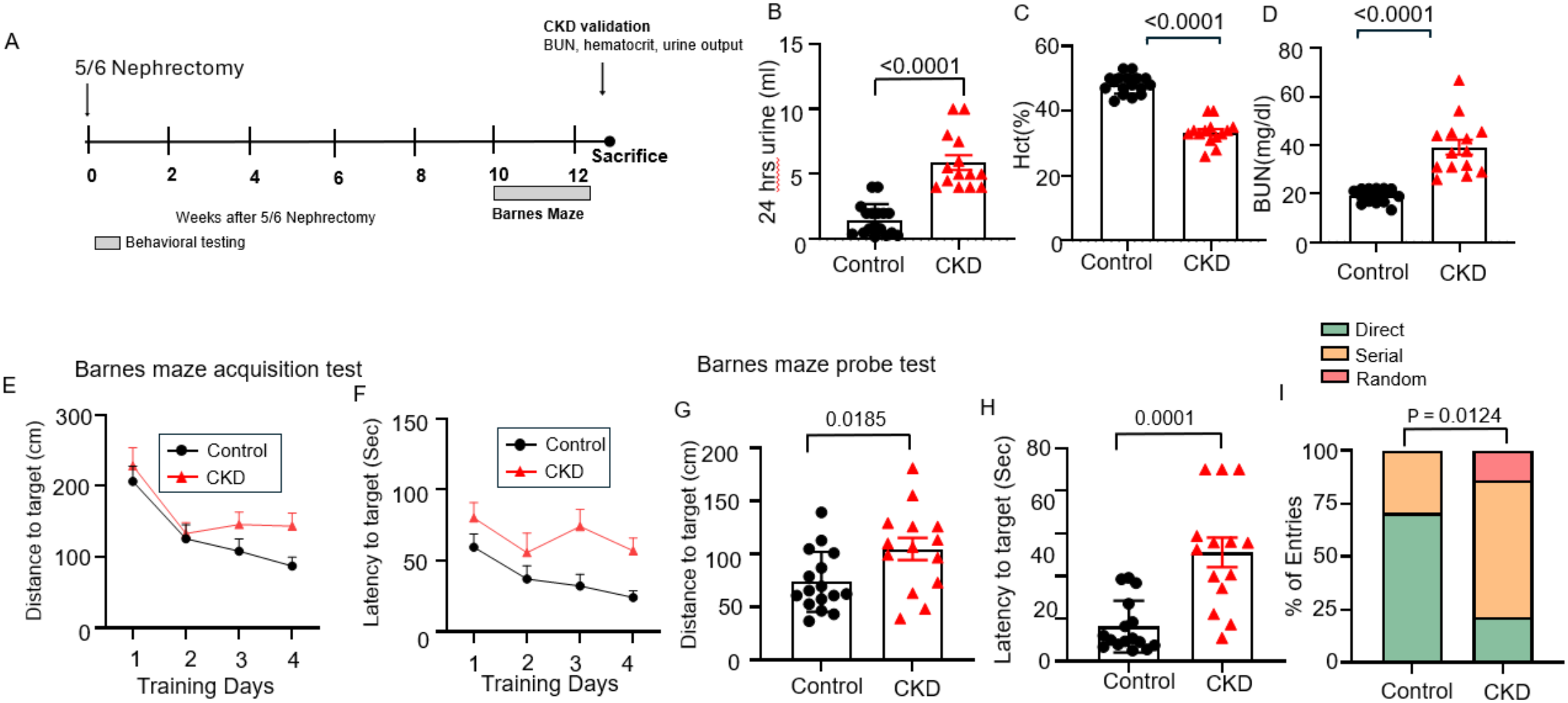
5/6 nephrectomy reproduces CKD-associated spatial memory impairment. (A) Experimental timeline for induction of CKD by 5/6 nephrectomy and subsequent behavioral and physiological assessments. (B–D) CKD characterization by 24-h urine output, hematocrit (Hct), and blood urea nitrogen (BUN), respectively. (E, F) Distance traveled to the target and latency to reach the target during Barnes maze acquisition, respectively. Two-way repeated-measures ANOVA with Geisser–Greenhouse correction revealed a significant effect of training day (E, P < 0.0001; F, P = 0.0001). The group effect was not significant for distance (E, P = 0.0748) but was significant for latency (F, P = 0.0195). No significant group × training-day interaction was observed (E, P = 0.4765; F, P = 0.2094). (G) Distance traveled to the target during the probe trial was significantly greater in CKD mice than in sham-operated controls (P = 0.0185). (H) Latency to reach the target during the probe trial was significantly longer in CKD mice than in sham-operated controls (P = 0.0001). (I) Distribution of direct, serial, and random search strategies during the probe trial differed significantly between sham-operated controls and CKD mice (P = 0.0124). Sample sizes (control/CKD): n = 17/14 (B–D), 16/14 (E–F), and 16/14 (G–I) mice. Data are presented as mean ± SEM where applicable. Statistical comparisons in B–D and G–H were performed using unpaired two-tailed t-tests. Search-strategy distributions were analyzed using Fisher–Freeman–Halton exact tests.

### CKD Is Accompanied by Renal and Hippocampal Inflammatory Changes

To determine whether CKD-associated cognitive impairment might be causally connected to inflammation, we examined the inflammatory responses in the kidneys and the hippocampus (Figure 3). mRNA expression of inflammatory cytokines IL-1β, TNF-α, and IL-6 was substantially elevated in CKD than in control kidneys (Figure 3A–C), indicating renal inflammation. In the hippocampus, mRNA for IL-1β and IL-6 were increased whereas that for TNF-α showed a trend but did not reach statistical significance (Figure 3D–F). Inflammation in the hippocampus was further supported by analysis of glial cell response. Glial fibrillary acidic protein (GFAP) is a structural protein and marker for astrocytes of the CNS^33^. Hippocampal GFAP fluorescence intensity was significantly higher in CKD mice than in controls (Figure 3G–H; see *inset* in Figure 4 for hippocampus anatomy). The total GFAP-positive area showed a trend towards an increase (Figure 3I). The size of astrocyte cells was not significantly different between CKD and control (Figure 3J). Together, these findings suggest increased hippocampal astrocytic reactivity in CKD mice.

**Figure 3.**
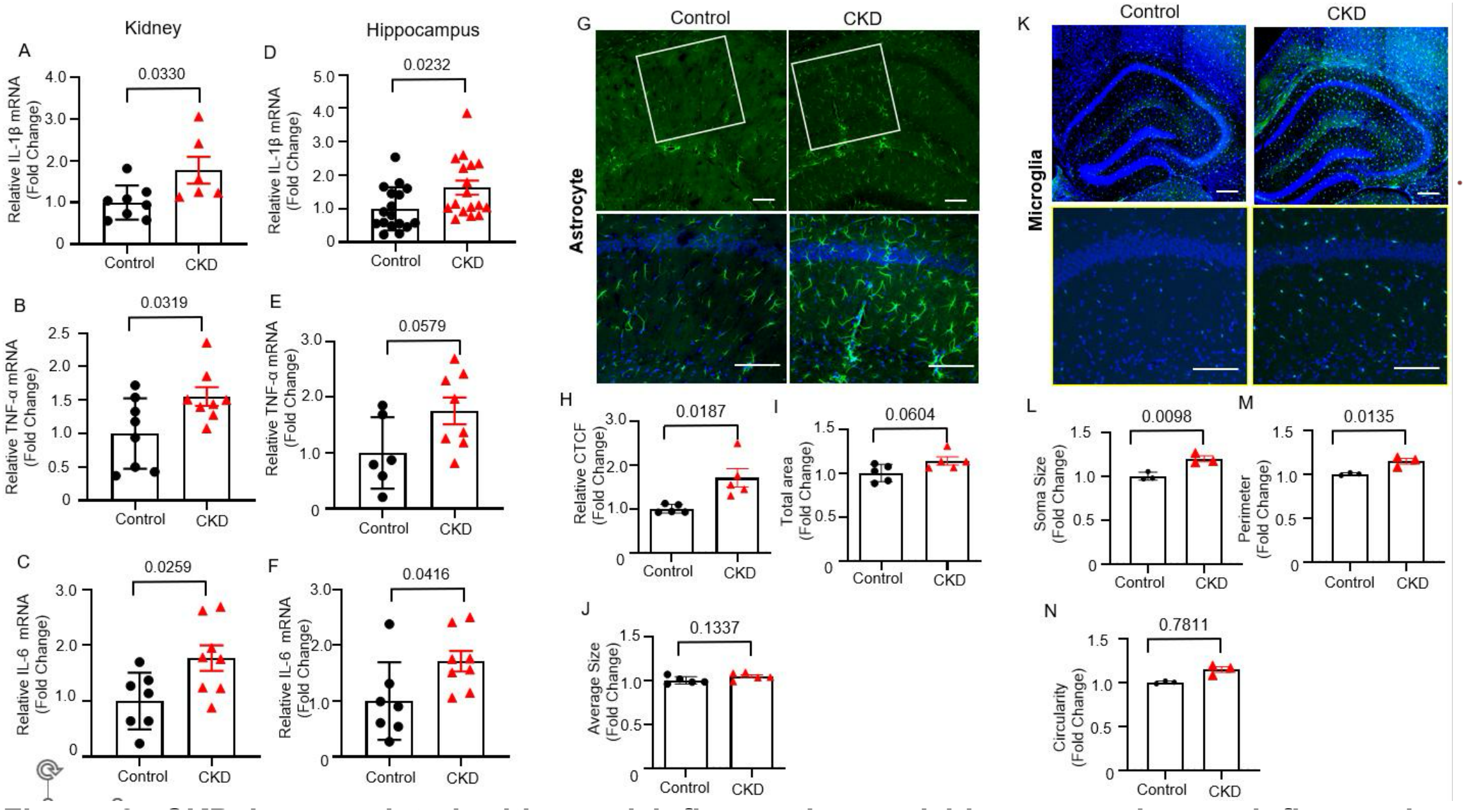
CKD is associated with renal inflammation and hippocampal neuroinflammation. (A-C) Renal mRNA expression of the inflammatory cytokines IL-1β, TNF-α, and IL-6 in sham and CKD mice. (D-F) Hippocampal expression of IL-1β, TNF-α, and IL-6 assessed by RT-qPCR. (G) Representative GFAP immunofluorescence images of the hippocampus. (H–J) Quantification of GFAP fluorescence intensity, total GFAP-positive area, and average astrocyte size, respectively. (K) Representative fluorescence images of hippocampal CX3CR1-GFP-positive microglia. (L–N) Quantification of microglial soma area, perimeter, and circularity, respectively. Scale bars = 200 µm. Sample sizes (control/CKD): n = 7–8/6–8 (A–C), 6–16/8–16 (D–F), 5/5 (H–J), and 3/3 (L–N) mice. Data are presented as mean ± SEM. Statistical significance was determined using unpaired two-tailed t-tests.

**Figure 4.**
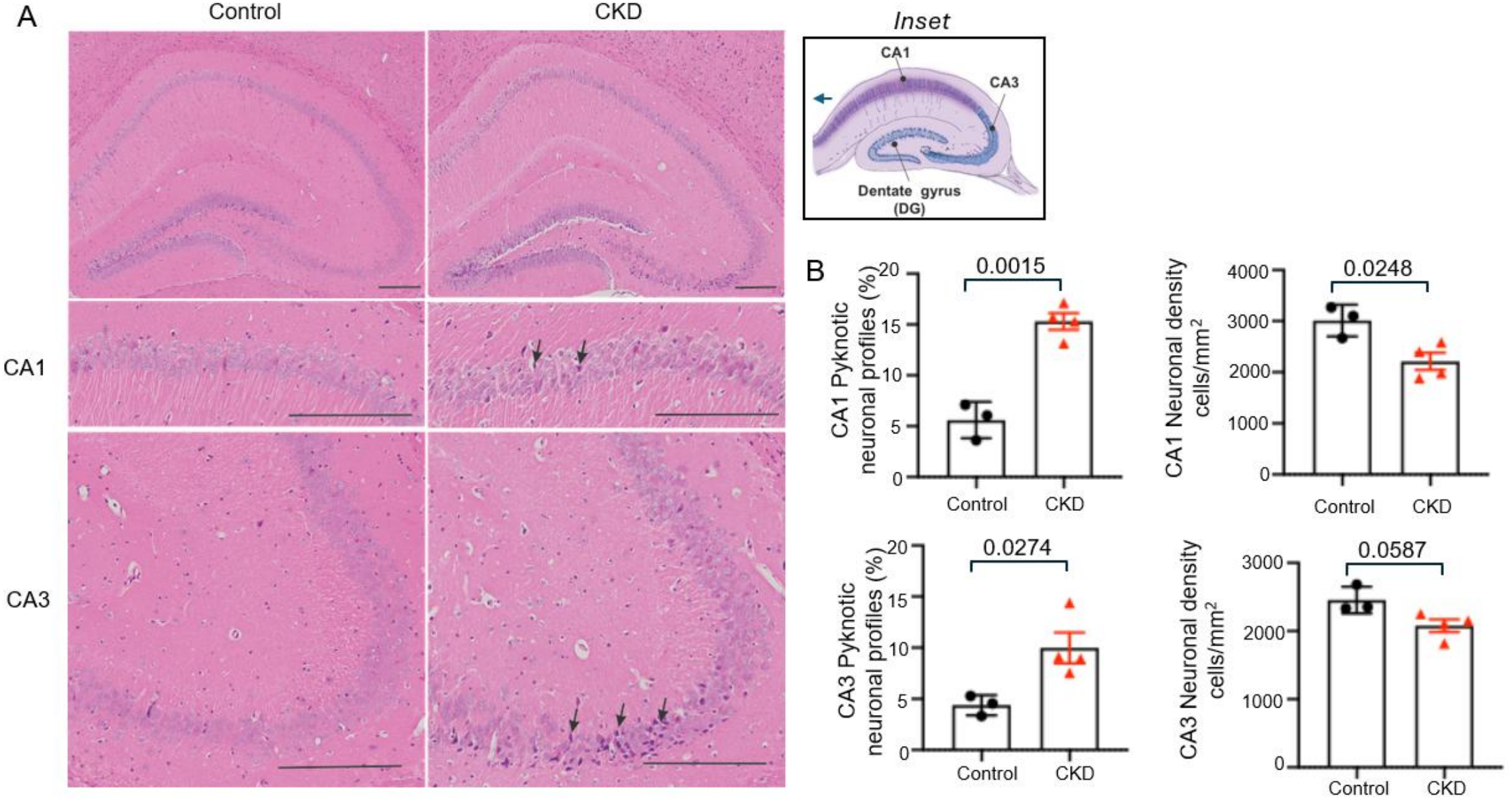
Hippocampal neuronal morphological alterations in CKD versus control mice. (A) Representative H&E-stained hippocampal sections from control and CKD mice showing the whole hippocampus and higher-magnification images of CA1 and CA3. Arrows indicate putative pyknotic neuronal profiles. Scale bars = 200 µm. *Inset* is schematic illustration of mouse hippocampus in coronal sections showing cornu ammonis 1 (CA1), 3 (CA3), and the dentate gyrus (DG). Arrow indicates medial. The hippocampus plays a critical role in spatial learning and memory. (B) Quantification of pyknotic neuronal profiles (%) and neuronal density (cells/mm²) in CA1 and CA3. Sample sizes (control/CKD): n = 3/4 (B) mice. Data are presented as mean ± SEM. Statistical significance was determined using Welch’s t-test.

CX3C motif chemokine receptor 1 (CX3CR1) is a receptor that binds the inflammatory chemokine CX3CL1. It is expressed in the brain’s resident macrophages microglia and infiltrating macrophages but not in other glial cells of the brain such as astrocytes and oligodendrocytes. We tracked CX3CR1-positive cells using mice carrying a heterozygous GFP-tagged CX3CR1 gene^34^. Mice carrying the GFP-tagged gene have normal immune response and no detectable phenotypes^34–36^. We found that the CX3CR1-GFP-positive microglia were enlarged in CKD versus control, as demonstrated by the increase in the size and perimeter of the soma (Figure 3K-M), morphological alterations associated with microglial activation. The morphometric measurement such as circularity was unchanged (Figure 3N). Collectively, these findings demonstrate that CKD-related cognitive impairment is associated with renal inflammation and increased hippocampal inflammatory cytokine expression and glial reactivity.

CNS inflammation may lead to neuronal injury. Supporting inflammation affecting spatial memory, we found that hippocampal pyramidal neurons in the cornu ammonis 1 (CA1) and CA3 regions of CKD mice exhibited increased nuclear pyknosis (karyopyknosis) vs in controls (Figure 4A, B). The density of pyramidal neurons in the CA1 region showed a modest decrease in CKD vs control mice. Neuronal density in the CA3 region showed a trend but not a significant decrease.

### Global *Tlr4* Deletion Attenuates CKD-Associated Spatial Memory Impairment

Activation of the TLR4 pathway induces the production and release of proinflammatory cytokines including IL-1β, TNFα, and IL-6^25^. We next examined the role of TLR4 in mediating hippocampal inflammation and cognitive dysfunction in CKD. Mice homozygous for global *Tlr4* deletion and WT littermate control were fed control or adenine diets. Compared to WT littermates, global deletion of *Tlr4* had no effects on 24-hour urine output, hematocrits, and BUN levels fed on control diets, nor did it affect the development and severity of CKD induced by adenine diets (Figure 5A-C). As shown in Figure 1E, F, WT CKD mice versus mice fed a control diet exhibited no difference in learning during Barnes maze acquisition (Figure 5D,E). Global deletion of Tlr4 did not alter learning in CKD versus control.

**Figure 5.**
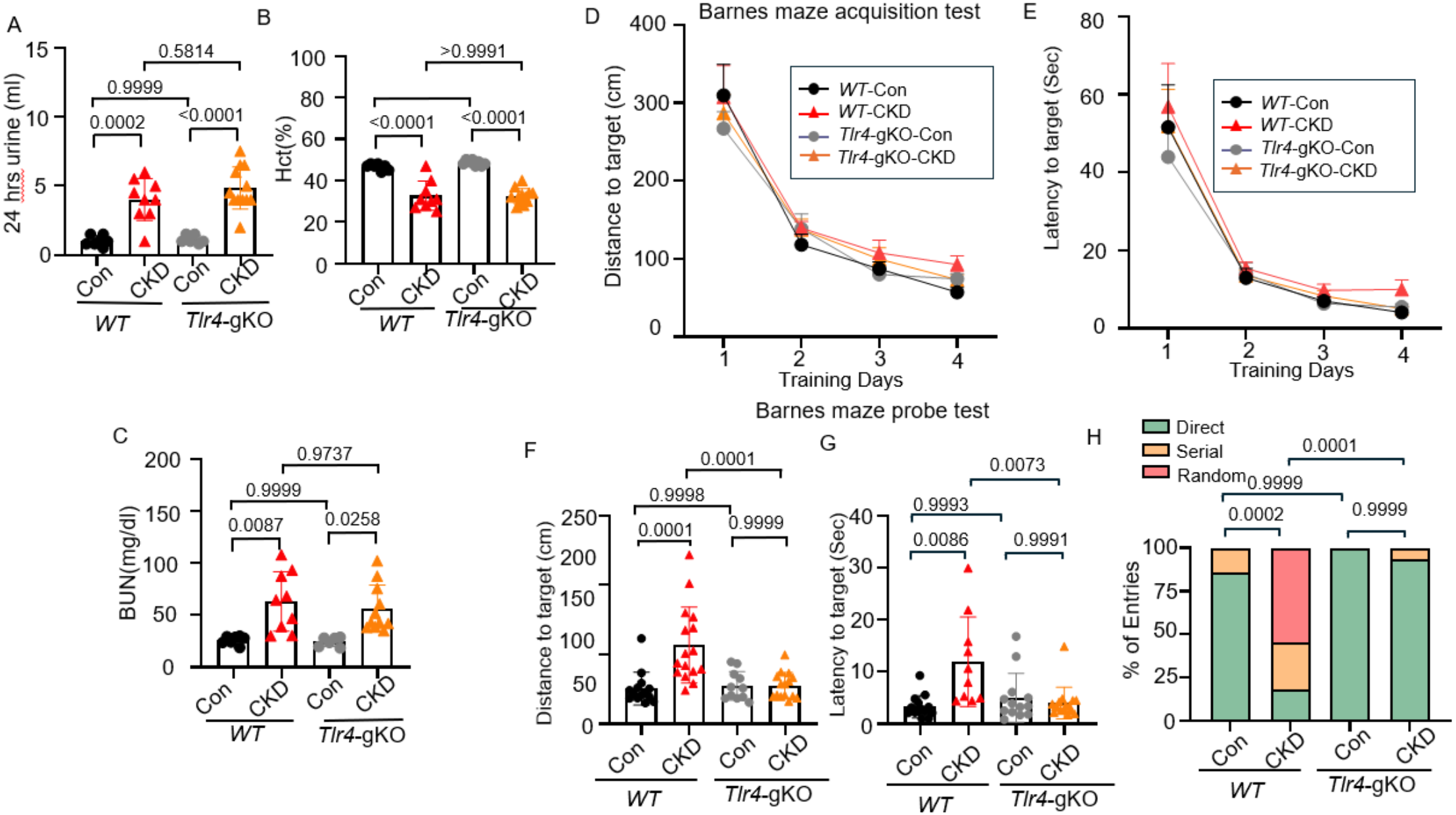
Global *Tlr4* deletion attenuates CKD-associated spatial memory impairment. (A–C) CKD severity assessed by 24-h urine output, hematocrit, and BUN, respectively, in WT control, WT CKD, Tlr4 global knockout (Tlr4-gKO) control, and Tlr4-gKO CKD mice. (D, E) Distance traveled to the target and latency to reach the target during Barnes maze acquisition, respectively. Two-way repeated-measures ANOVA with Geisser–Greenhouse correction revealed a significant effect of training day for both distance and latency (P < 0.0001 for both), but no significant overall group effect (D, P = 0.5727; E, P = 0.6285) or group × training-day interaction (D, P = 0.7317; E, P = 0.8985). (F) During the probe trial, WT CKD mice traveled a significantly greater distance to the target than WT controls (P = 0.0001), whereas Tlr4-gKO CKD mice traveled a significantly shorter distance than WT CKD mice (P = 0.0001). No significant difference was observed between WT and Tlr4-gKO controls (P = 0.9998) or between Tlr4-gKO control and CKD mice (P = 0.9999). (G) During the probe trial, WT CKD mice exhibited significantly longer latency to reach the target than WT controls (P = 0.0086), whereas Tlr4-gKO CKD mice exhibited significantly shorter latency than WT CKD mice (P = 0.0073). No significant difference was observed between WT and Tlr4-gKO controls (P = 0.9993) or between Tlr4-gKO control and CKD mice (P = 0.9991). (H) Distribution of direct, serial, and random search strategies during the probe trial. Search-strategy distributions differed significantly between WT control and CKD mice (P = 0.0002) and between WT CKD and Tlr4-gKO CKD mice (P = 0.0001). No significant differences were observed between the two control groups (P = 0.9999) or between Tlr4-gKO control and CKD mice (P = 0.9999). Sample sizes (WT-Con/WT-CKD/Tlr4-gKO-Con/Tlr4-gKO-CKD): n = 7/9/6/11 (A–C), 14/11/13/16 (D–E), 14/11/11/15 (F–G), and 14/11/11/15 (H) mice. Data are presented as mean ± SEM where applicable. Probe-trial distance and latency were analyzed by two-way ANOVA followed by Šídák’s multiple-comparisons test. Search-strategy distributions were analyzed using Fisher–Freeman–Halton exact tests.

Global deletion of *Tlr4* yet markedly improves CKD-induced spatial memory retention deficit (Figure 5F-H). WT CKD mice traveled considerably farther to reach the target position than WT controls; the CKD-induced increased distance to reach the target was attenuated by *Tlr4*-gKO (Figure 5F). The CKD-induced increased latency to reach the target in WT mice was also attenuated by *Tlr4*-gKO (Figure 5G). Search strategy analysis showed the increased randomness in search for the target in CKD was also attenuated by *Tlr4*-gKO (Figure 5H). Thus, global *Tlr4* deletion protects against hippocampus-dependent spatial memory impairment in CKD without affecting renal failure severity.

### Neuron-Specific *Tlr4* Deletion Attenuates CKD-Associated Spatial Memory Impairment

TLR4 is expressed on the cell surface of various immune cells including circulating and tissue-resident macrophages (such as brain microglia), dendritic cells, mononuclear and polymorphic neutrophils and lymphocytes. Beyond immune cells, TLR4 is also expressed in epithelial and endothelial cells and in neurons, highlighting its broader role in tissue surveillance^37–39^. The role of TLR4 in immune cells is established but is less studied in neurons. We investigated the role of neuronal TLR4 in CKD-associated cognitive impairment. Homozygous *Tlr4*-floxed (*Tlr4^f/f^*) mice were crossed with *Syn1*-Cre mice (*Syn1*-Cre) to produce neuron-specific *Tlr4*-conditional knockout (cKO) mice. Floxed mice without *Syn1*-Cre allele were used as controls. Adenine induced renal dysfunction in control as well as neuronal *Tlr4*-deleted mice (Figure 6, A–C). The severity of CKD evident by changes in BUN and hematocrit and by 24-hour urine output was not different between the two groups. During Barnes maze acquisition, distance traveled to the target progressively decreased across training days in all groups without a statistically significant difference between any two groups compared (Figure 6D). Acquisition latency decreased across training days in all groups, with a significant overall group effect but no significant group × training-day interaction (Figure 6E).

**Figure 6.**
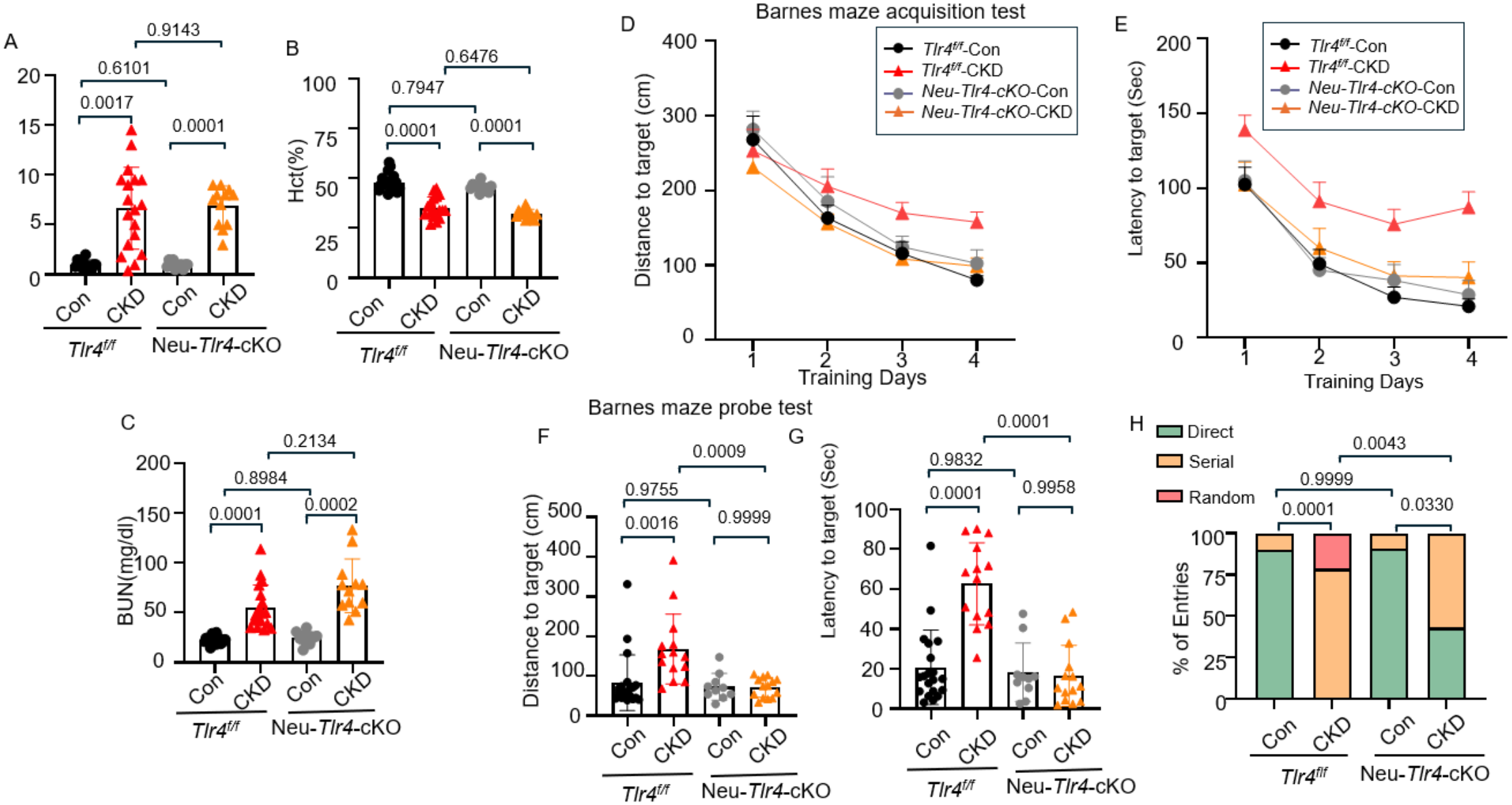
Neuron-specific *Tlr4* deletion attenuates CKD-associated cognitive dysfunction. (A–C) CKD severity assessed by 24-h urine output, hematocrit, and BUN, respectively, in Tlr4^f/f^ control, Tlr4^f/f^ CKD, neuronal Tlr4 conditional knockout (Neu-Tlr4-cKO) control, and Neu-Tlr4-cKO CKD mice. (D, E) Distance traveled to the target and latency to reach the target during Barnes maze acquisition, respectively. Two-way repeated-measures ANOVA with Geisser–Greenhouse correction revealed a significant effect of training day for both distance and latency (P < 0.0001 for both). The overall group effect was not significant for distance (D, P = 0.0913) but was significant for latency (E, P = 0.0002). No significant group × training-day interaction was observed (D, P = 0.3458; E, P = 0.6439). (F) During the probe trial, Tlr4^f/f^ CKD mice traveled a significantly greater distance to the target than Tlr4^f/f^ controls (P = 0.0016), whereas Neu-Tlr4-cKO CKD mice traveled a significantly shorter distance than Tlr4^f/f^ CKD mice (P = 0.0009). No significant difference was observed between the two control groups (P = 0.9999) or between Neu-Tlr4-cKO control and CKD mice (P = 0.9755). (G) During the probe trial, Tlr4^f/f^ CKD mice exhibited significantly longer latency to reach the target than Tlr4^f/f^ controls (P = 0.0001), whereas Neu-Tlr4-cKO CKD mice exhibited significantly shorter latency than Tlr4^f/f^ CKD mice (P = 0.0001). No significant difference was observed between the two control groups (P = 0.9832) or between Neu-Tlr4-cKO control and CKD mice (P = 0.9958). (H) Distribution of direct, serial, and random search strategies during the probe trial. Search-strategy distributions differed significantly between Tlr4^f/f^ control and CKD mice (P = 0.0001) and between Tlr4^f/f^ CKD and Neu-Tlr4-cKO CKD mice (P = 0.0043). Sample sizes (Tlr4^f/f^-Con/Tlr4^f/f^-CKD/Neu-Tlr4-cKO-Con/Neu-Tlr4-cKO-CKD): n = 20/16/11/12 (A–C), 20/16/11/15 (D–E), 20/14/10/14 (F–G), and 20/14/10/14 (H) mice. Data are presented as mean ± SEM where applicable. Probe-trial distance and latency were analyzed by two-way ANOVA followed by Šídák’s multiple-comparisons test. Search-strategy distributions were analyzed using Fisher–Freeman–Halton exact tests.

In the probe test for memory retention, CKD caused an increase in the traveled distance and latency in control mice while neuronal deletion of *Tlr4* attenuated the increases (Figure 6F, G). Search strategy analysis showed a significant difference in the overall distribution of search strategy between control and CKD in mice without *Tlr4* deletion (Figure 6H). The difference in the search strategy distribution between control and CKD, however, was blunted in neuronal *Tlr4*-deleted mice (Figure 6H). Thus, neuronal *Tlr4* deletion ameliorates CKD-associated spatial memory deficits independently of effects on renal function.

## Discussion

CKD is a global pandemic affecting ∼10% of the population worldwide. It is associated with neurological abnormalities affecting the peripheral as well as central nervous system. The central neurological abnormalities range from acute or subacute uremic encephalopathy manifested as sensorium confusion and involuntary motor activities including seizures, to chronic cognitive deficits^40,41^. Cognitive neurological complications can occur in early renal dysfunction before reaching end-stage kidney disease (ESKD) and are associated with adverse clinical outcomes with profound impact on functional independence and quality of life^4,42^. Cognitive impairment affects approximately 25–62% of patients with non-dialysis CKD and up to 70% of older adults receiving maintenance dialysis, although reported prevalence varies according to patient characteristics and the methods of cognitive assessment^4,43^.

CKD-associated cognitive deficits include impairment in attention, executive function, processing speed, memory, and visuospatial abilities^44,45^. They are believed to arise from overlapping biological processes including retained uremic solutes, cerebrovascular and blood-brain barrier (BBB) dysfunction, systemic and neuroinflammation, oxidative stress, mitochondrial impairment, and altered neurotransmission^46,47^. Underlying causes of CKD such as diabetes and hypertension may play important roles in processes such as cerebrovascular injuries. Other factors particularly reduced clearance and retention of solutes and metabolites and CKD-induced brain inflammation, also play important roles. These abnormalities affect reduced neuronal and synaptic functions leading to impaired cognition.

TLR4 is expressed in immune cells including monocytes, macrophages, dendritic cells and tissue resident macrophages such as brain glial cells^48,49^. It is also expressed at a lower level on some non-immune cells including epithelium, endothelium and neurons. The function of TLR4 includes recognition of exogenous molecules known as pathogen-associated molecular patterns (PAMPs), in particular lipopolysaccharides (LPS) molecules from gram-negative bacteria^50^. It is also involved in the recognition of endogenous damage-associated molecular patterns (DAMPs) molecules, mediating signaling pathway activated by tissue repair and inflammatory responses.

In the present study, we examine the role of neuronal TLR4 in CKD-associated cognitive impairment using two mouse CKD models. Among the potential cognitive deficits, we focus on memory retention using Barnes maze test because it is one of the most reliable cognitive function tests in rodents. We provide evidence to support the notion that neuronal TLR4 signaling is an important component of the kidney–brain axis underlying cognitive dysfunction in CKD mice. We find renal and hippocampal inflammatory changes, with a pro-inflammatory hippocampal environment characterized by increased proinflammatory cytokine expression and astrocytic and microglial activation. Global *Tlr4* deletion preserves spatial memory without affecting the severity of CKD and renal dysfunction. More importantly, neuron-specific *Tlr4* deletion reproduces the cognitive benefit without affecting renal function. Collectively, these observations extend the kidney–brain-axis framework by identifying neuronal TLR4’s contribution to the CKD-associated cognitive phenotype.

A number of experimental models have been used to examine the mechanisms underlying cognitive impairments associated with CKD^32,51^. We chose dietary adenine-induced nephropathy and 5/6 nephrectomy for CKD models. The 5/6 nephrectomy model does not require introduction of exogenous agents. It reflects a sterile tissue injury activating innate TLR4-mediated inflammatory response. Because of susceptibility, the 5/6 nephrectomy model is predominantly performed in 129/Sv mouse strain^52^. In relatively resistant mouse strains, such as C57BL/6, superimposition of additional injuries is often required for CKD induction^53^. In contrast, dietary adenine feeding induces CKD in BL6, 129/Sv strains or mixed backgrounds, offering additional advantages of different genetic backgrounds besides as additional models^51,54^. The consistency of our findings across two CKD models of distinct mechanisms strengthens the conclusion.

In Barnes maze behavioral testing, we found no differences in learning ability between CKD and control mice. That is, the progressive reduction in distance to target in the first 4-day training days was no difference between the two groups. CKD mice yet exhibited marked impairments in memory (during probe test) versus control mice. These are reflected in the multiple measured parameters including distance to target, latency to target, and search strategy reflecting randomness^55,56^. Together, these findings suggest that CKD primarily impairs spatial-memory retention and efficient spatial navigation rather than affecting learning/task acquisition.

Activation of TLR4 leads to production and release of proinflammatory cytokines including TNF-α, IL-1β, IL-6 and Type 1 interferons. These occur through Myeloid differentiation primary response 88 (MyD88) and MyD88-independent TIR-domain–containing adaptor–inducing interferon-β (TRIF) adaptor, respectively^57^. We found that CKD-associated cognitive impairment occurred alongside increases in TNF-α, IL-1β and IL-6 in both the kidney and the hippocampus. Along with increased hippocampal expression of inflammatory cytokines, we observe increased astrocytic and microglial reactivity. CKD mice show increased GFAP fluorescence intensity in the hippocampus, suggesting an astrocytic response. CX3CR1-GFP–positive microglia exhibit increased soma size and perimeter, morphological changes consistent with altered microglial states responding to inflammatory stress. Previous studies have reported a connection between systemic inflammation and neuroinflammatory responses, and the connection is causative for CKD-related cognitive impairment^7,47^. In addition, Zimmermann et al.^12^ reported that CKD enhances microglial inflammasome activation in the brain; other studies have also demonstrated the role of inflammatory signaling in neuronal dysfunction and cognitive impairment^10,28^. Furthermore, circulating levels of cytokines are increased in rodent and human CKD^58^; CKD is associated with blood-brain barrier disruption^59^. Thus, circulating DAMP ligands released from kidney injury, such as high-mobility group box 1 (HMGB1), may contribute to TLR4 signaling in the brain, potentially facilitated by CKD-associated BBB disruption. Overall, our data together with published literature support the notion that renal inflammation leads to brain inflammation contributing to the abnormal kidney-brain communication in CKD.

Glial cells are non-neuronal cells that provide essential support for neurons. Microglia are resident immune cells of the CNS essential for the defense mechanisms. Microglial TLR4 activation releases cytokines to mediate inflammation or repair and contribute to neuroinflammation and neurodegenerative processes^28^. Astrocytes are crucial for neuronal function by maintaining local chemical homeostasis, regulating neurotransmitters and supporting synaptic activity. Our findings of increased inflammatory cytokines and reactive microglia and astrocytes in the hippocampus of CKD mice suggest that neuroinflammation may contribute to memory impairment by altering neuronal excitability, synaptic plasticity, and hippocampal circuit function. Given that microglial TLR4 is the main CNS source of TLR4-driven neuroinflammation, neuronal injury in neuroinflammation results from cytokines released by glia or abnormal glial–neuronal interactions. Accordingly, the beneficial effects of global Tlr4 deletion on spatial memory may involve attenuation of systemic inflammation and microglial activation. Our finding that neuronal *Tlr4* deletion attenuates memory deficits raises interesting perspectives supporting more recent emerging evidence that hippocampal neurons also express TLR4, although at a lower level than microglia^60^. To this support, a recent study also reported that neuronal TLR4 activation directly impairs synaptic plasticity, memory formation, and cognition, independent of microglial cytokine production^19^.

In conclusion, we show that experimental CKD is associated with renal inflammation, hippocampus-dependent spatial-memory impairment, and increased production of hippocampal inflammatory cytokines and glial reactivity. Selective deletion of Tlr4 in neurons attenuates the CKD-associated spatial-memory retention deficit, indicating a role for neuronal TLR4 in CKD-related cognitive function. These findings support the importance of kidney-brain communication and a functional role for neuronal innate immune signaling in CKD-associated cognitive impairment. Future studies of upstream signals and downstream neuronal mechanisms will uncover possible treatment targets for cognitive impairment in CKD.

## Data sharing statement

All data needed to evaluate the conclusions in the paper are presented in the paper, Supplementary Materials and in the Supporting data values file. Source data are provided with the paper.

## Acknowledgements

We thank the Neurobehavioral Core, Iowa Neuroscience Institute, University of Iowa and Dr. Shane Heiney for advice.

## Author contributions

DK and JX designed and conducted most experiments and analyzed the data. C-LH supervised the project. DK and JX wrote the initial draft and C-LH wrote the final paper. All authors participated in the writing of the manuscript and approved the final version of the submitted manuscript.

## Figure Legends

**Supplementary Figure S1. Methodology, search strategy classification, quality control, and quantification of Barnes maze test.** (A) Criteria used to classify search strategies as direct/spatial, serial, or random. (B) Schematic representation of the Barnes maze probe-trial setup and trajectory analysis. During the probe trial, the escape box was removed while the former target-hole location remained unchanged. (C) Schematic examples of direct, serial, and random search trajectories. (D) Examples for quality-control workflow for probe-trial inclusion and exclusion for wildtype (WT) versus *Tlr4*-deleted (KO) on control versus CKD. (E) Calculation of the percentage of mice using each search strategy relative to the total number of included mice in each experimental group.

**Supplementary Figure S2. Representative Barnes maze probe-trial trajectories, spatial occupancy heat maps, and videos in control and CKD mice with or without neuronal *Tlr4* deletion.** (A) Representative movement trajectories of control and adenine-treated *Tlr4*-floxed and neuronal *Tlr4* conditional knockout mice during the Barnes maze trial. Blue lines indicate movement trajectories, and red circles indicate the target-hole locations. (B) Representative spatial occupancy heat maps illustrating the distribution of time spent within the arena during the probe trial. Warmer colors indicate higher relative occupancy, whereas cooler colors indicate lower relative occupancy. Color scales were independently normalized to the maximum occupancy of each animal. (C) Representative video recordings illustrating search behavior in the four experimental groups (Supplementary Videos S5–S8). The escape box was removed during the probe trial while the target-hole location remained unchanged from during the acquisition phase. Without the escape box mice continued searching for escape despite correctly identifying the target-hole location.

**Supplementary Table S1.**
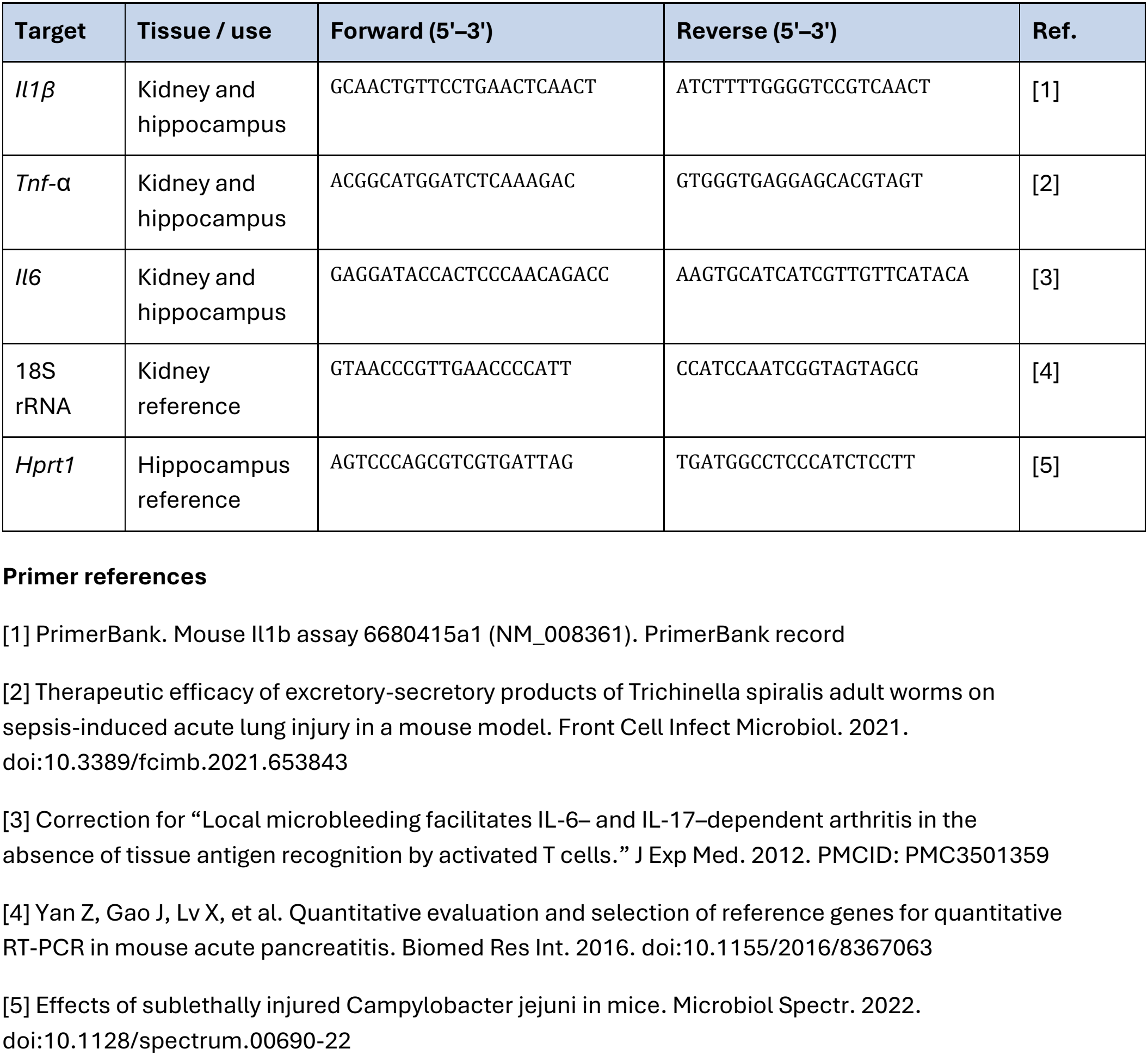
Mouse RT-qPCR primer pairs.

