## Supplementary Figures S1 and S2 for "Neuronal Toll-Like Receptor 4 Signaling Contributes to Cognitive Dysfunction in Chronic Kidney Disease"

A Search strategy classification and analysis

Classification criteria (trial, up to first encounter with the former target hole

| Strategy | Criteria |
| --- | --- |
| **Direct/ Spatial** | Direct approach to the target or an adjacent hole with minimal incorrect-hole investigations. |
| **Serial** | Sequential investigation of consecutive holes in a clockwise or counterclockwise direction. |
| **Random** | Non-sequential investigation of holes, often accompanied by crossings of the central arena. |

B Barnes maze setup and analysis

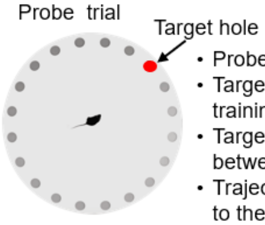


- Probe trial (escape box removed)
- Target hole: same location as in training
- Target hole location changes between individual mice
- Trajectory analyzed from trial start to the first encounter with the target hole

C Examples of search strategies

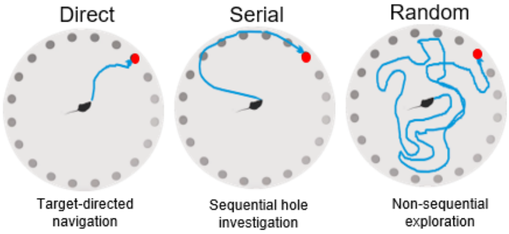


D Probe-trial quality control

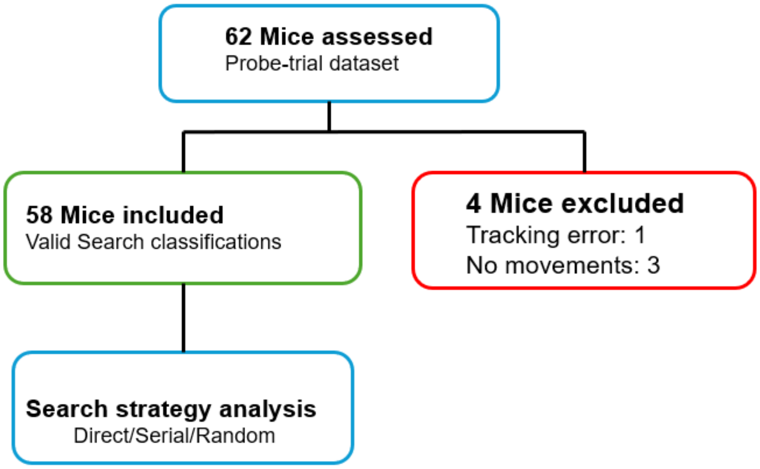


E. Quantification of search strategies

$$\text{Search strategy (\%)} = \frac{n_{\text{strategy}}}{N_{\text{included}}} \times 100$$

**Supplementary Figure S1. Methodology, search strategy classification, quality control, and quantification of Barnes maze test.** (A) Criteria used to classify search strategies as direct/spatial, serial, or random. (B) Schematic representation of the Barnes maze probe-trial setup and trajectory analysis. During the probe trial, the escape box was removed while the former target-hole location remained unchanged. (C) Schematic examples of direct, serial, and random search trajectories. (D) Examples for quality-control workflow for probe-trial inclusion and exclusion for wildtype (WT) versus *Tlr4*-deleted (KO) on control versus CKD. (E) Calculation of the percentage of mice using each search strategy relative to the total number of included mice in each experimental group.

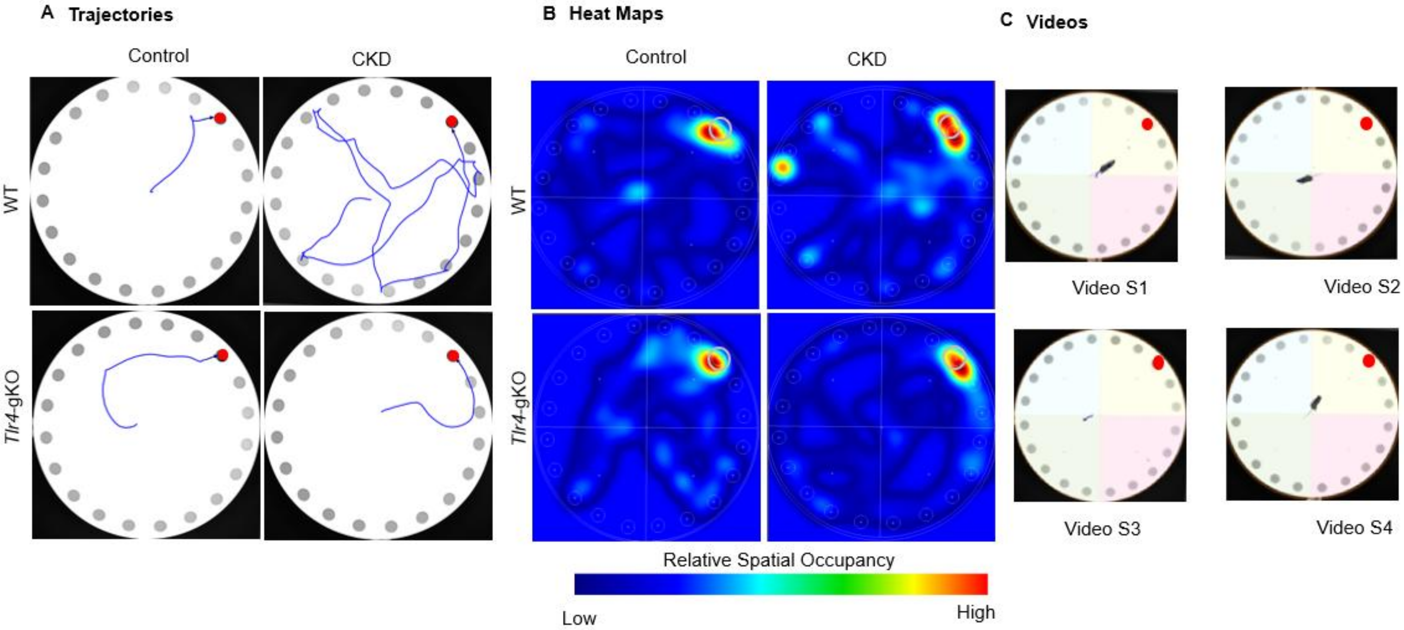



**Supplementary Figure S2. Representative Barnes maze probe-trial trajectories, spatial occupancy heat maps, and videos in control and CKD mice with or without neuronal *Tlr4* deletion.** (A) Representative movement trajectories of control and adenine-treated *Tlr4*-floxed and neuronal *Tlr4* conditional knockout mice during the Barnes maze trial. Blue lines indicate movement trajectories, and red circles indicate the target-hole locations. (B) Representative spatial occupancy heat maps illustrating the distribution of time spent within the arena during the probe trial. Warmer colors indicate higher relative occupancy, whereas cooler colors indicate lower relative occupancy. Color scales were independently normalized to the maximum occupancy of each animal. (C) Representative video recordings illustrating search behavior in the four experimental groups (Supplementary Videos S5–S8). The escape box was removed during the probe trial while the target-hole location remained unchanged from during the acquisition phase. Without the escape box mice continued searching for escape despite correctly identifying the target-hole location.
